# Spillover into non-reservoir birds drives adaptive evolution in avian influenza viruses

**DOI:** 10.64898/2026.12.27.776997

**Authors:** Kathryn E Kistler, Louise Moncla, Trevor Bedford

**Affiliations:** Vaccine and Infectious Disease Division, Fred Hutchinson Cancer Center, Seattle, WA, USA; Howard Hughes Medical Institute, Seattle, WA, USA; Department of Pathobiology, University of Pennsylvania, Philadelphia, PA, USA

## Abstract

A large diversity of influenza A viruses continually circulate in the wild, aquatic avian reservoir, where it commonly spills over into other hosts including humans, non-human mammals, and non-reservoir birds. Evolution of influenza viruses within various avian hosts dictates not only the continued persistence of avian influenza virus (AIV), but also its potential to effectively infect and transmit between mammals. Here, we characterize the evolution of AIV in the reservoir and how it is impacted by jumps into other bird hosts. We find that the mutation spectrum, but not the underlying mutation rate, is impacted by avian host groups. Selection for protein-coding changes increases when the virus jumps into non-reservoir avian hosts and we identify host-specific mutations that repeatedly occur after transitions into particular non-reservoir host groups. Rates of reassortment drop in non-reservoir hosts. These changes in adaptive evolution and reassortment between avian hosts show that evolution of AIV in birds is not a uniform process, but instead depends intricately on the species and ecology of the bird hosts.

## Introduction

Birds, and in particular waterfowl (*Anseriformes*) and shorebirds (*Charadriiformes*), are reservoir hosts for influenza A virus. Among them circulates a large diversity of avian influenza viruses (AIV) composed of 16 hemagglutinin (HA) and 9 neuraminidase (NA) subtypes that frequently reassort to form over a hundred HxNx subtypes. Though precise prevalence rates depend on location, season, year, and sampling strategies, surveillance of wild bird populations in the European Union from 2019-2023 found 4.7-16.8% of birds to be PCR-positive at the time of testing ^1–5^, and similarly, a multi-decade study in North America detected influenza in around 10% of migratory waterfowl, with higher prevalence in the summer ^6^. A study of North American mallards found 60.8-76.1% were infected within the first year of life ^7^.

The AIV reservoir is a source for spillovers into other hosts including both mammals, such as humans, pigs and seals, and other non-reservoir birds like chickens, owls and hawks. These spillovers are often dead-end infections but have also resulted in multiple pandemics followed by continuing endemic transmission, including the 1918 H1N1, 1957 H2N2, 1968 H3N2 and 2009 human influenza pandemics, all of which were fully or partially (via reassortment) a result of AIV spillover ^8^. Transmission from bird to other mammals has also resulted in the H3N8 horse enzootic ^9^, the H3N2 dog enzootic ^10^ and the current H5N1 panzootic in non-reservoir wild birds, poultry, cows, and other mammals ^11,12^. Because of their pandemic potential, AIV spillovers are monitored and specific AIV mutations have been well-documented as mammalian-adaptive within a subset of subtypes. Comparatively less attention has been paid to whether switching avian hosts modifies the evolutionary dynamics of AIV.

Here, we look at the evolutionary consequences of AIV transmitting from reservoir to non-reservoir birds, including both domesticated and wild species. Though AIV can readily infect a large range of avian hosts, it is presumably best adapted to the reservoir and transmission in non-reservoir species likely imposes selective pressures from altered host biology (cellular receptors, innate immunity, etc) and ecology (population structure, transmission mode, etc).

We investigate the impact of avian host category on mutation rate and spectrum, nonsynonymous mutation accumulation, repeated evolution of specific mutations, and reassortment. Rather than focusing on a particular subtype or spillover event, we look for broad evolutionary trends in how the very adaptable influenza virus (including both high-path and low-path AIV) responds to switching avian hosts. We profile evolutionary signatures in the reservoir and find that moving from reservoir to non-reservoir birds consistently alters features of viral evolution, whether the non-reservoir species is domesticated or wild. The virus has a modified mutation spectrum and increased adaptive evolution including recurrent host-specific mutations in non-reservoir avian hosts.

## Results

### Phylogenies show continuous evolution of influenza genomic segments as the virus jumps avian species and reassorts

To trace the evolution of avian influenza virus (AIV) over time as it has transmitted between different avian host species, we built phylogenies for each of the 6 internal segments (PB2, PB1, PA, NP, M, NS) and for each of the 16 HA types (H1-H16) and 9 NA types (N1-N9) that are observed in avian hosts. To do this, we downloaded all influenza A sequences with an avian host from GenBank, separated sequences by segment, classified them by the host’s phylogenetic order and status as wild versus domestic, and subsampled the sequences to roughly a 2:1 ratio of wild to domestic sequences spread as evenly as possible over time. The enrichment of wild sequences aims to capture evolution of the virus in the wild reservoir that seeds spillovers into other avian species. We further categorized the host for each sequence into categories based on the major groups of birds AIV has been sampled from and also by ecologic factors (Figure 1A). We designate each sequence as being sampled from a reservoir or non-reservoir host, specifying wild shorebirds (gulls and terns) as the reservoir for H13 and H16 viruses and wild waterfowl as the reservoir for all other AIV (Figure 1B). We performed discrete trait analysis (DTA) on host categorization and HxNx subtype to create time-resolved mutation-annotated trees with subtype, host category, host’s status as domestic versus wild, and host’s reservoir status inferred on internal branches (Figure 1C). For analyses in this manuscript, we require internal branches to have a confidence of 90% or greater for a given DTA trait assignment and otherwise consider that branch to be ambiguous for that trait.

**Figure 1:**
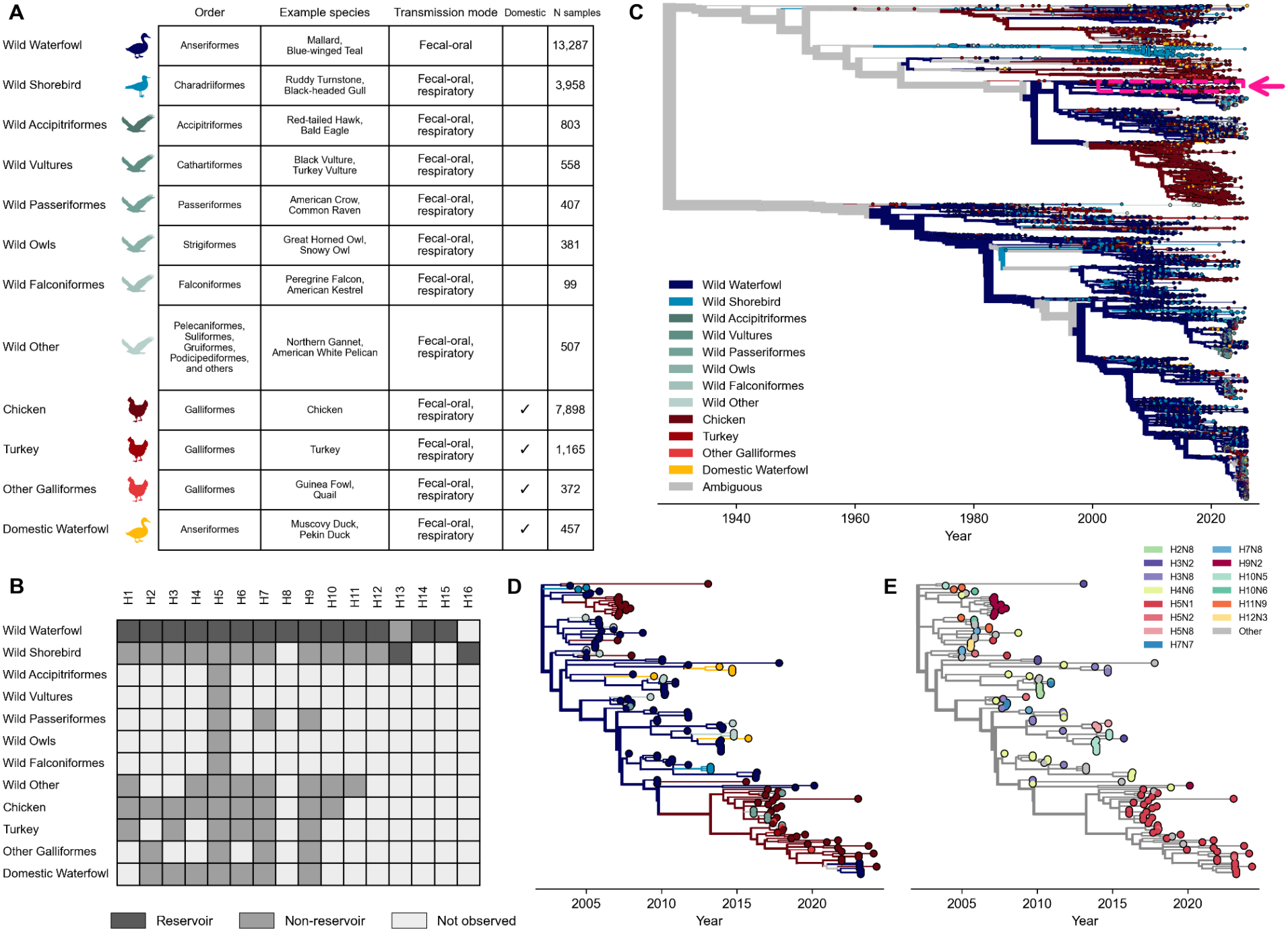
Avian influenza virus regularly spills from reservoir hosts to other avian species. A) Phylogenetic order, example species, transmission mode, and whether the host is domesticated are given for the main categories of birds influenza has been sampled from. The number of samples included in our analyses of the PB2 segment is also listed (other genomic segments have similar but not exactly the same number of samples). B) HA types where at least 10 available sequences of the host category are indicated with dark grey (for reservoir hosts) or light grey (for hosts that are not a reservoir of this HA type). C) Time-resolved phylogenetic tree of 29,998 PB2 segment sequences with tips colored according to host category. Internal branches are colored if discrete trait analysis assigned a host category with at least 90% confidence. This phylogeny is viewable at <u>nextstrain.org/groups/blab/avian-influenza/pb2</u>. D) Zoomed view of an example clade (indicated by the pink box and arrow in panel C) showing transmission of influenza from the reservoir to non-reservoir species. Colors are the same as in panel C. E) The example clade with each tip colored by the HxNx subtype of the sample, showing frequent reassortment. Subtypes that are observed on fewer than 3 tips in this clade are grouped into “other”.

Our dataset comprises 125 different HxNx combinations and, while some HAs (H8, H9, H16) nearly always pair with a particular NA, most reassort quite promiscuously (Supplementary Figure 1). Despite frequent jumps between species and considerable reassortment, the influenza genome displays continuous evolution on each segment that is, largely, not confined to subtype-specific lineages. For instance, the evolution of the AIV PB2 segment forms two major geographically-distinct lineages of mixed hosts and subtypes (Figure 1C-E). For this reason, we analyze the evolution of each internal segment, HA type, and NA type as a whole rather than confining the analysis to specific subtypes. The number sequences per host category for each subtype is given in Supplementary Figure 2. In keeping with this approach of studying general, rather than subtype-specific, features of AIV evolution in reservoir versus non-reservoir bird hosts, we do not separate highly-pathogenic avian influenza (HPAI) from low pathogenic avian influenza (LPAI) (Supplementary Figure 3).

### Host species impact the mutation spectrum of AIV

Host species can influence viral evolution by impacting the underlying rate of mutation, either by altering the number of mutations per replication cycle ^13^ or the replication frequency ^14^. To investigate the impact of avian host on the mutation rate of the virus, we calculated rates of evolution at four-fold degenerate sites between the different host categories. Four-fold degenerate sites are nucleotide positions where any possible mutation will be synonymous and are considered a good estimate of the neutral mutation rate. We reconstructed the sequence at each internal branch to count the number of observed mutations at four-fold degenerate sites on branches of each host category, then normalized by the number of four-fold degenerate sites in the gene and the amount of time (in years) spent on branches of that category. We estimate the rate of evolution as the mean of four-fold degenerate rates across all 8 segments and use the same methodology to compute for human influenza viruses H3N2 and H1N1pdm, as a point of comparison. We find that influenza A evolves at roughly the same neutral rate across all categories of avian and human hosts (Figure 2A).

**Figure 2:**
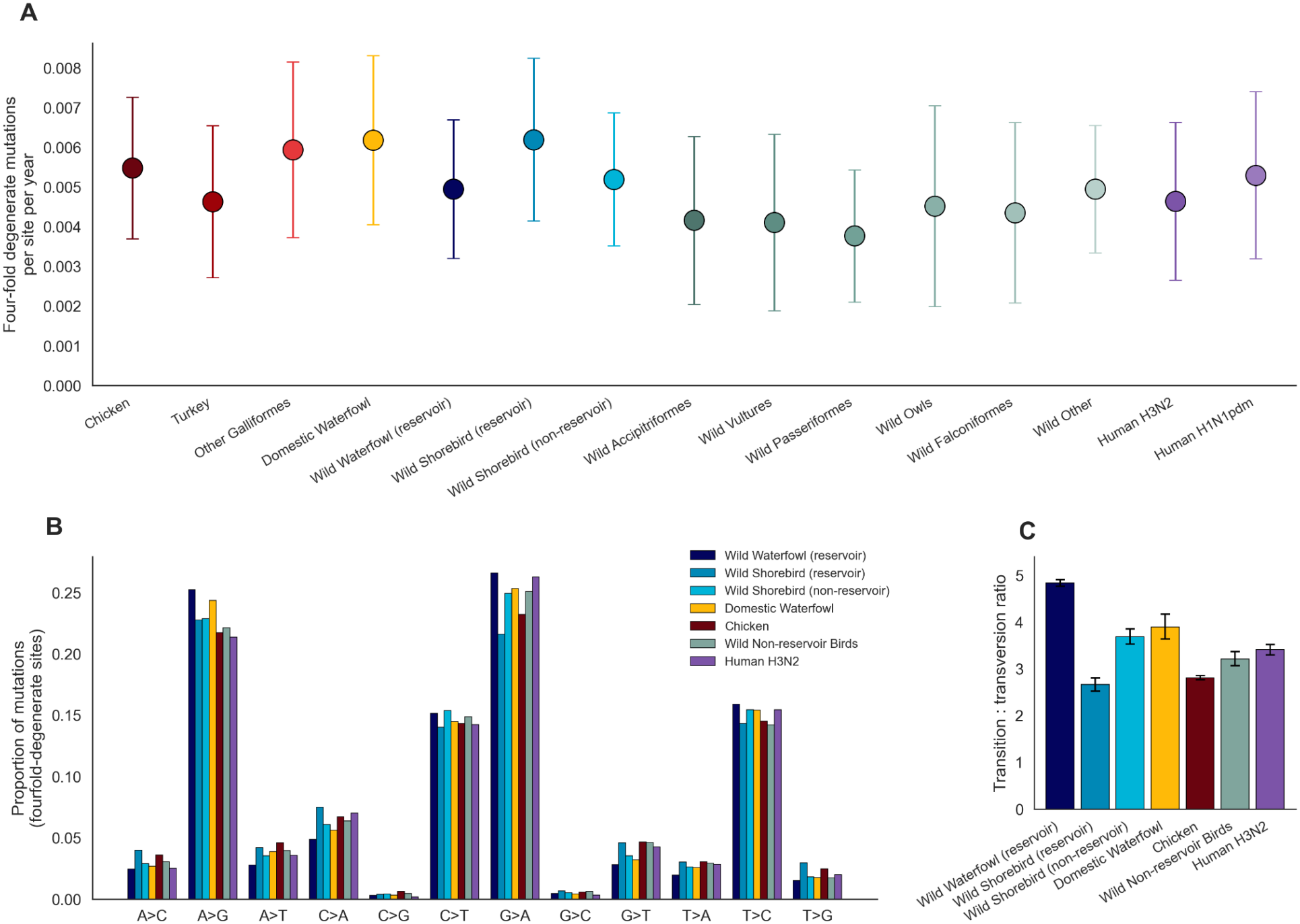
Avian host type impacts mutation spectrum of influenza virus, but not the overall mutation rate. A) Mean mutation rate (per site per year) at four-fold-degenerate sites across the 8 genomic segments calculated for each avian host category and the two human seasonal influenza A subtypes. Error bars show ±1 standard deviation across the 8 segments. B) Proportion of mutations falling into each of the 12 mutation types at fourfold-degenerate sites, for wild waterfowl (reservoir), wild shorebirds (reservoir), wild shorebirds (non-reservoir), domestic waterfowl, chicken, wild non-reservoir birds, and human H3N2. Wild non-reservoir birds is a pool of accipitriformes, vultures, passeriformes, owls, falconiformes, and other wild birds. C) Transition to transversion mutation ratio at fourfold-degenerate sites for the same host categories as in B. Error bars show 95% confidence intervals from 2000 bootstrap resamples of internal branches.

Though we do not observe a difference in the neutral mutation rate, we next looked at whether the types of mutations occurring are also the same between host categories. To do this, we quantified the proportion of fourfold-degenerate mutations that fall into each of the 12 nucleotide mutation types (Figure 2B). As expected, transition mutations (which swap more chemically-similar nucleotides) are enriched across all host species. However, we noticed that wild waterfowl consistently have especially high transition mutation proportions relative to the other hosts. This observation is borne out by computing the transition to transversion ratio, which varies somewhat between host categories and is markedly higher in wild waterfowl. This result does not change when we use only internal segments to compute these rates and ratios (Supplementary Figure 4). Of particular note is the finding that the transition to transversion ratio differs in the same species of birds depending on ecological context (wild versus domestic waterfowl) and also between reservoir hosts depending on the species (wild waterfowl versus reservoir shorebirds). For waterfowl, the transition to transversion ratio seems to be driven by HPAI viruses (which commonly result in respiratory and gastrointestinal infection) versus LPAI viruses (gastrointestinal only), suggesting the mode of infection can alter mutation spectra in the same host species (Supplementary Figure 5). This result agrees with a detailed examination of host-dependent mutational spectra by Ruis et al ^15^, who attribute altered spectra to host-varying modes of transmission (e.g. primarily gastrointestinal versus primarily respiratory).

### dN/dS is elevated in non-reservoir avian host species

Understanding whether AIV displays different adaptive evolution in reservoir versus non-reservoir bird hosts could provide insight into how adaptive evolution is shaped by species and ecological context. Additionally, because human spillovers of avian influenza arise almost entirely from contact with domesticated birds, understanding adaptive evolution in these non-reservoir species could inform adaptive risk within this interface. Here, we assessed whether the adaptive evolution of influenza differs among reservoir and non-reservoir hosts by calculating dN/dS across all reservoir versus non-reservoir branches, for the 8 major influenza proteins (Figure 3A). dN/dS is a ratio of protein-coding changes to synonymous mutations (which are presumed to be evolutionary neutral on the whole), so higher dN/dS values indicate increased adaptive evolution or diminished purifying selection. We find that both categories of hosts have the highest dN/dS in NS1, then NA and HA, followed by the genes encoding the polymerase (PB2, PB1 and PA) along with NP and M1. Non-reservoir hosts have higher dN/dS ratios for every gene and this difference is due to an increase in the observed nonsynonymous, but not synonymous, rate of mutation (Figure 3B). The genome-wide per-site rate of nonsynonymous mutation is about 1.7x on non-reservoir host branches versus reservoir host branches. Calculating dN/dS by host category reveals that both wild waterfowl and wild shorebird reservoirs consistently have the lowest dN/dS, and domesticated galliformes (chicken, turkey, etc) and wild non-reservoir birds (hawks, eagles, owls, crows, etc) have the highest (Figure 3C). In the HA and NA proteins, domesticated galliformes and wild non-reservoir birds have similar dN/dS to human H3N2.

**Figure 3:**
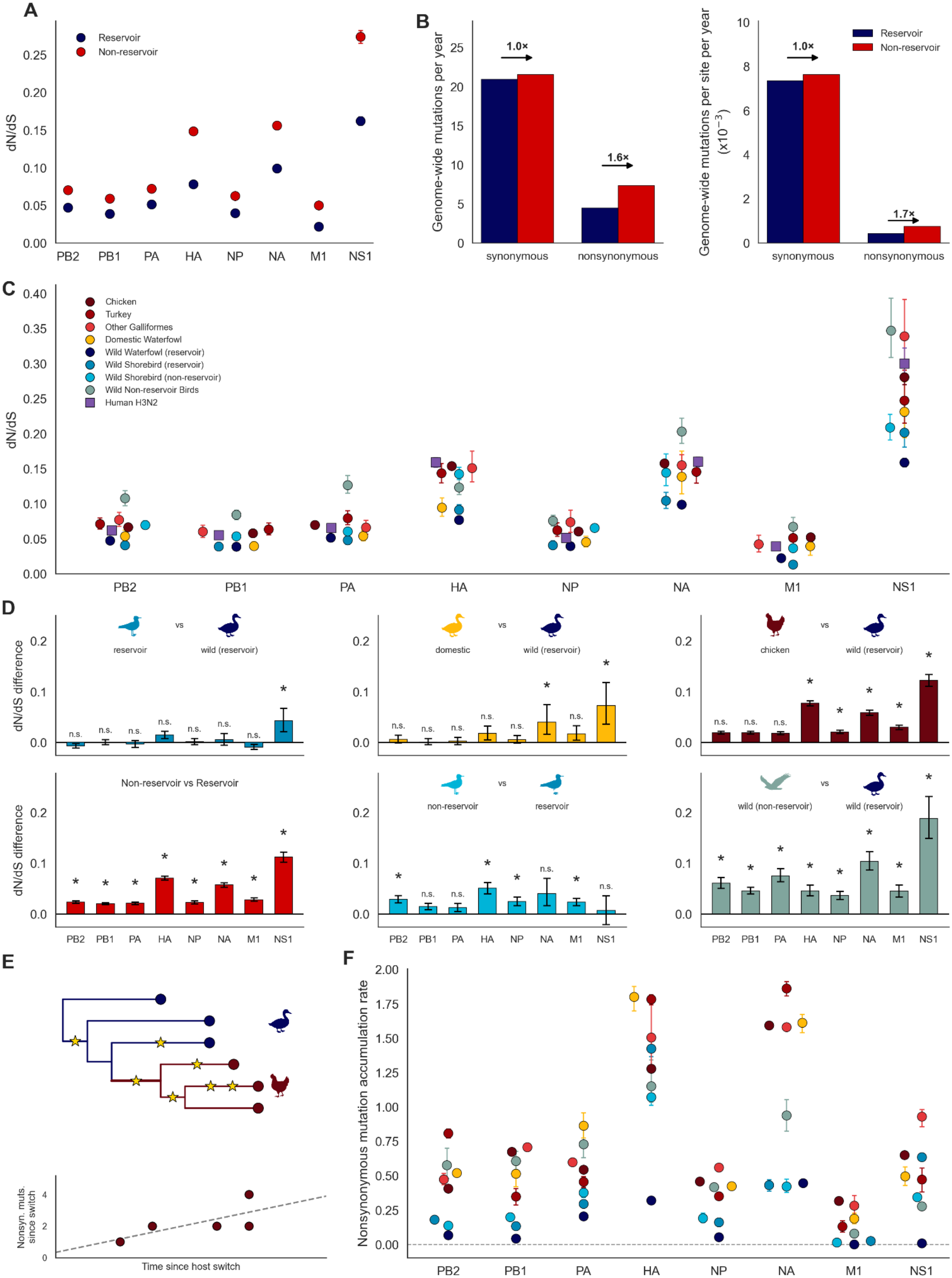
Avian influenza has elevated dN/dS in non-reservoir host species. A) Pooled dN/dS for the 8 major genes, calculated for reservoir and non-reservoir avian host branches. Error bars show 95% confidence intervals from 2000 bootstrap resamples of branches. B) Rate of synonymous and nonsynonymous mutation for reservoir and non-reservoir avian host categories. Left: sum of mutations on reservoir (or non-reservoir) branches across the 8 major genes, normalized by the number of years on those branches. Right: mutations per available site per year, calculated as the sum of mutations across the 8 major genes normalized by site-years (the number of synonymous (or nonsynonymous) sites times years on branches). Arrows indicate the fold-change in mutation rate (non-reservoir relative to reservoir). C) dN/dS per gene calculated for specific avian host categories and human H3N2 influenza. Wild Non-reservoir Birds pools branches of accipitriformes, vultures, passeriformes, owls, falconiformes, and other wild birds. Error bars show 95% confidence intervals from bootstrap branch resampling. D) Difference in dN/dS between pairs of host categories, by gene. 95% confidence intervals are from branch bootstrapping. Asterisks indicate a minimum dN/dS difference of 0.02 and a one-sided branch permutation test with Bonferroni-corrected p<0.01. E) Schematic showing the method for computing rates of nonsynonymous mutation accumulation after a host-switch event. Mutations are indicated on branches of the phylogeny by stars. The regression is fit on nonsynonymous mutations and time since host switch for each non-reservoir branch (here, chicken). F) Rate of nonsynonymous mutation accumulation after host-switching for all non-reservoir host categories is compared to the reference rates in the reservoir groups.

Though we attribute mutations on internal branches to the child host, it is possible that some or all of these mutations occurred in an unsampled ancestral host. A bias towards sampling chickens versus wild waterfowl could skew our analysis to inferring many mutations to have occurred in chickens, when in reality, they occurred in an unsampled reservoir. To exclude the possibility that this is driving the dN/dS differences we observe, we repeat the same analysis, but exclude transition branches where the host switches (Supplementary Figure 6). Removing host-transition branches from the calculation results in little-to-no change in dN/dS for most hosts and actually a slight increase for some genes in the other galliformes, non-reservoir shorebirds and wild non-reservoir birds categories.

Wild shorebirds are the reservoir for H13 and H16 subtypes of AIV (Figure 1B), but can become infected by other subtypes as well, allowing a comparison of how AIV evolves differently in the exact same bird species when they are infected by subtypes they are a reservoir for (which are presumably well adapted to shorebirds) versus other subtypes (which are likely better adapted to waterfowl). We find that dN/dS is significantly higher in non-reservoir versus reservoir wild shorebirds (Figure 3C-D) in 4 out of 8 genes, consistent with the assumption that the virus is best adapted to the reservoir hosts and will undergo increased protein-coding adaptation in non-reservoir hosts. The biggest difference in dN/dS between non-reservoir and reservoir shorebirds is in HA, followed by NA, which makes sense as shorebirds’ reservoir status is dictated by the HA and, to a lesser extent, NA subtype.

A similar comparison of dN/dS between wild and domestic waterfowl can be made to see the impact of domestication on dN/dS. Depending on the farm, domestic waterfowl are often raised on land without access to water, meaning that AIV transmission does not always occur through the fecal-water-oral route that it does in wild waterfowl. Additionally, domestic waterfowl are raised in isolated populations so when AIV is introduced into a farm, naive hosts are all being infected by the same subtype. This is in contrast to continually mixing populations of wild migratory waterfowl that are hosts of a wide diversity of subtypes and around two-thirds of them are infected within the first year of life ^7^. Comparing dN/dS between wild and domesticated waterfowl indicates that these ecological differences impart selection for protein-coding changes in the NA and NS1 genes (Figure 3C and D).

While Figure 3A-D aggregate the host-specific effects on dN/dS across all HA and NA subtypes, we observe an increase in dN/dS from reservoir to non-reservoir birds on the HA and NA genes of most individual subtypes as well (Supplementary Figure 7). For some subtypes (such as H1, H11, N3 and N9) there is a sizable difference in the dN/dS ratio between reservoir and non-reservoir hosts while for others (like H5, H6, and N8) the difference is much smaller. This does not correlate with how prevalent sequences of these subtypes are in non-reservoir species, with non-reservoir hosts being 33.6%, 32.9%, 32.0%, and 62.2% of H1, H11, N3, and N9 sequences, respectively, and 71.2%, 39.6% and 30.2% of H5, H6 and N8 sequences.

The dN/dS metric counts mutations at the point they arise, but does not measure the persistence of these mutations as the virus spreads. In other words, a nonsynonymous mutation that occurs on a terminal branch is counted the same as a nonsynonymous mutation that occurs at the base of a large clade. To evaluate the persistence of protein-coding change, we simply quantify the number of nonsynonymous mutations that have accumulated after host-switch events as a function of time in the non-reservoir host (Figure 3E). We compare these rates to the rates of nonsynonymous mutation accumulation in the reservoir and find that, after switching from waterfowl into domestic hosts, the rate increases across all genes (Figure 3F). Interestingly, we see that both reservoir and non-reservoir shorebirds have similar accumulation rates to waterfowl in all genes except HA and NS1 and that, whereas non-reservoir shorebirds have higher dN/dS than their reservoir counterparts in many genes, this is not true for mutation accumulation rates.

### Host-specific mutations that repeatedly occur during AIV transmission in non-reservoir species

After observing that AIV has an increased dN/dS ratio in non-reservoir avian hosts, indicating the virus evolving protein-coding changes to adapt to these hosts, we sought to identify specific adaptive mutations underlying this evolutionary adjustment to switching hosts. Since there are many independent instances of AIV spillover from reservoir to non-reservoir, a strong indicator of a beneficial mutation is one that occurs repeatedly after host transition. We thus looked for host-specific adaptive mutations as those occurring over and over again in a non-reservoir host and rarely in the reservoir. We focus on chicken and non-reservoir wild shorebird because those categories have the most sequences (Figure 1A, Supplementary Figure 2).

More specifically, we identify every amino acid substitution that happens on a chicken branch then tally the total number of times this mutation occurs on chicken branches. If that tally exceeds the occurrence threshold (see Figure 4A or methods), we assemble a 2x2 contingency table describing the occurrences of this mutation on chicken branches with relation to the number of times it occurred on reservoir branches and total number of amino acid substitutions on both categories of branches (Figure 4A). From the contingency table, we calculate an odds ratio and compute a one-sided Fisher’s exact p-value, then use Bonferroni correction for multiple testing. We consider a mutation to have occurred repeatedly in a host-specific fashion if the occurrence threshold is met, the odds ratio is 3 or greater, and the corrected p-value is below 0.05. The same process was repeated for non-reservoir wild shorebirds.

**Figure 4:**
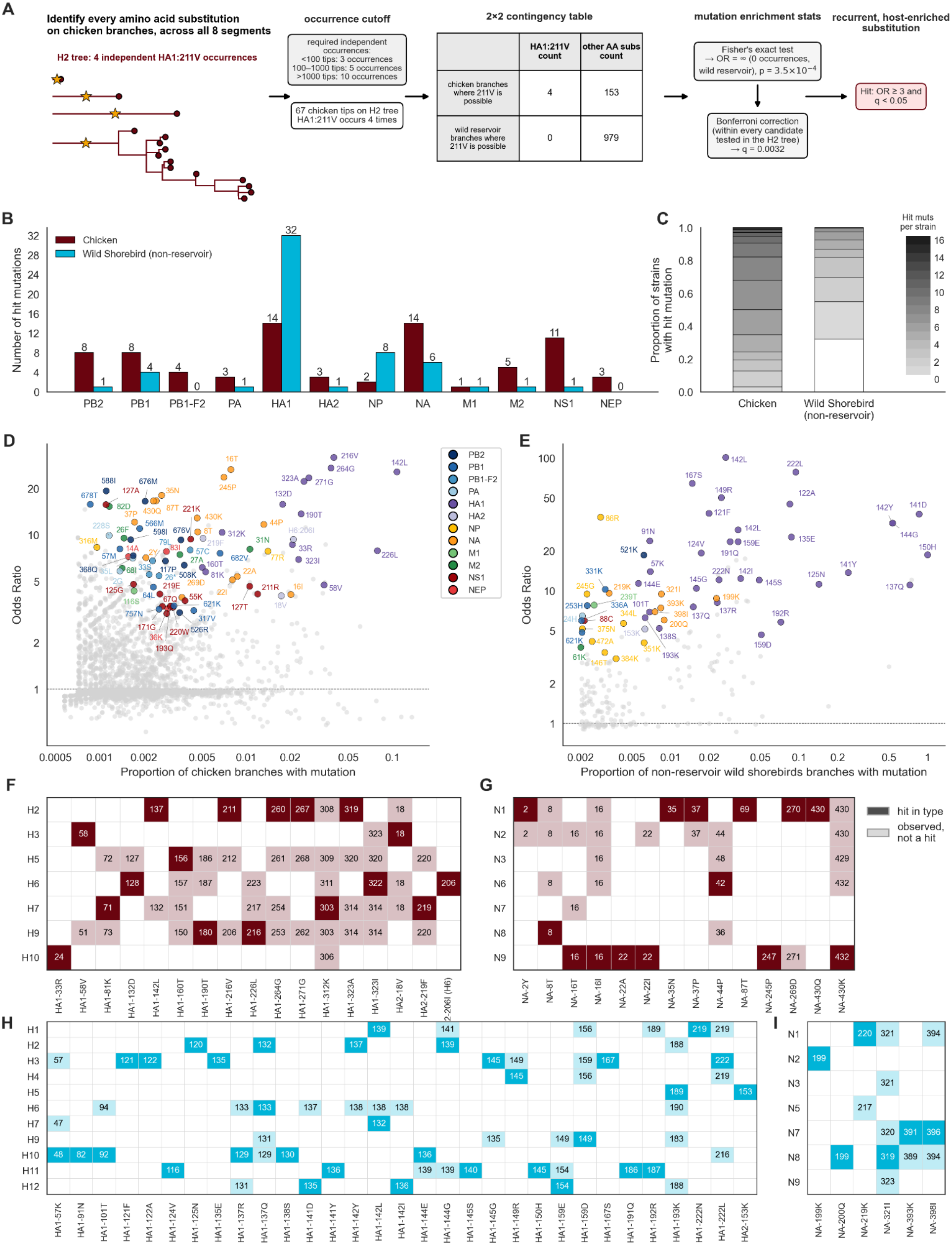
Recurrent, host-specific substitutions that occur when avian influenza infects chicken and non-reservoir wild shorebird. A) Schematic of the odds ratio test used to classify a substitution as a “hit,” illustrated with the example of the chicken mutation HA1 211V, on the H2 subtype tree. Every independent occurrence of each substitution on chicken branches is identified from the tree; then only substitutions clearing an occurrence cutoff are tested. A 2×2 contingency table of substitution counts on chicken versus wild reservoir branches is evaluated by a one-sided Fisher’s exact test, and resulting p-values are Bonferroni-corrected. Counts in the 2×2 contingency table are limited to branches where the substitution is possible (ex: where 211 is not V). A substitution is called as a hit if odds ratio ≥ 3 and q < 0.05. B) Number of “hit” substitutions per gene for chicken and non-reservoir wild shorebirds. C) Distribution of the number of “hit” substitutions present per genome, for chicken and non-reservoir wild shorebirds. This analysis is limited to samples for which we have the sequence of all 8 segments (n=2,626 chicken, n=2,154 shorebird). D) Odds ratio versus the proportion of chicken branches carrying substitutions exceeding the occurrence threshold. Each point is a mutation and “hits” are highlighted with a color according to gene and labeled with their amino acid position. HA and NA positions are given in a common coordinate system (H3 numbering for HA, N2 numbering for NA). Both axes are log scale and the y-axis scale is condensed 1:10 below 1 to focus only on substitutions enriched on chicken branches. E) Same as (D), but for non-reservoir wild shorebirds. F) HA subtypes where the chicken “hit” substitutions are observed. Darker cells mark subtypes in which a substitution is a “hit”, lighter cells show subtypes where it is observed on chicken branches but does not meet the “hit” criteria, and white cells mark subtypes where the substitution is not observed on chicken branches. The x-axis lists positions in a shared coordinate system and the text in each cell gives the position in that subtype’s native coordinate system. G) Same as (F), but for NA. H,I) As in (F,G), for non-reservoir wild shorebirds.

In chickens, we identify “hit” substitutions in all genes with the greatest number in HA, NA and NS1 (Figure 4B). Of the samples where we have sequences for all 8 segments, 99% of chicken sequences have at least one of these “hit” substitutions and 76% have at least 5 (Figure 4C). In non-reservoir shorebirds, the “hits” are largely concentrated in HA, with a handful in NP and NA and a few elsewhere in the genome. Sixty-seven percent of shorebirds have one or more “hit” substitution, and 13% have 5 or more. For this analysis, we separate HA into its component subunits HA1 (which binds host cell receptors and is the primary target of neutralizing antibodies) and HA2 (which mediates host cell membrane fusion), and for both chicken and non-reservoir shorebirds the vast majority of HA “hits” are in HA1.

All “hit” substitutions identified are plotted according to their odds ratio and the proportion of branches they occur on (Figure 4D/E), illustrating the enrichment in non-reservoir hosts as well as repeated nature of the mutation (which is reflective of its selective coefficient). Of the 76 chicken-enriched and 56 shorebird-enriched substitutions, only PB1 621K appears in both lists. Though we cannot find mention of this exact mutation in the literature, PB1 621R (another positively-charged amino acid) is known to increase viral replication and transmission in pigs along with NP 351K, which we identify as shorebird-enriched ^16^. Other chicken-enriched mutations such as PB2 598I ^17^, PB2 588I ^18^, and PB2 676M ^19^, are known to be mammalian-adaptive by increasing transcription and/or replication. It is not clear whether these mutations have the same impact on polymerase activity in chickens as they do in mammalian cells. We do not identify mutations, such as PB2 627K and 701N, that are known to increase replication in humans via host-specific interactions with the host protein ANP32A ^20^, though this may not be surprising as 627K has been noted to be tolerated, but not beneficial, in chickens ^21^. Another mutation we identify, PB1 317V, has been shown to increase polymerase activity in chicken cells ^22^. Wild waterfowl primarily have a lysine at NP 77, but this residue frequently mutates to arginine in chickens- a mutation that is known to affect viral replication by removing post-translational acetylation of this residue ^23^.

Several shorebird-enriched mutations occur at positions previously identified to be under positive selection (NP 146, 375, 384, 472) as cytotoxic T lymphocyte epitopes in human H3N2 viruses ^24^, and M1 239T was selected during mouse adaptation of H9N2 viruses ^25^. Three of the identified chicken-enriched M2 mutations (26F, 27A, and 31N) are known resistance mutations to the antiviral drugs amantadine and rimantadine ^26,27^.

Besides these substitutions to the internal segments, we also identify many hits within HA and NA. Host-switch-enriched substitutions in HA and NA are determined on the tree of each subtype separately, but for convenience are plotted together on Figure 4D/E using a common coordinate system (H3 for HA and N2 for NA). Figure 4F-I indicate the subtype where each HA and NA “hit” substitution is identified as well as any other subtype where that substitution occurred, even if it didn’t meet our criteria for a “hit”.

Strikingly, some HA mutations occur every time, or almost every time, AIV enters shorebirds. For instance, HA1 141D (135D in native coordinates) occurs 12 separate times in shorebirds on the H12 tree and it is found in H12 in 186/187 shorebird samples (Supplementary Figure 8). On the H11 tree, 150H (145H in native coordinates) arose 14 times in shorebirds and is present in 100% of the samples. Similarly, 75 of 80 wild shorebirds infected by H2 viruses have 142Y (137Y in native coordinates) after this mutation arose 8 separate times. The degree of evolutionary parallelism in these examples suggests there is very strong selection for certain changes to HA when influenza switches into non-reservoir wild shorebirds. Here we find the shorebird-enriched mutations localize around the receptor-binding pocket (Supplementary Figure 9), with particular enrichment at the 130-loop, 150-loop and the residues between. Though AIV binds ɑ-2,3 sialic acids in both wild waterfowl and shorebird hosts, there are host-specific differences in other parts of the sialic acid receptors between these reservoir hosts ^28^. This, along with the vast majority of non-reservoir shorebird recurrent mutations occurring in HA and the fact that shorebirds act as a reservoir to H13 and H16 subtypes, suggests that this region of the HA protein is crucial for shorebird infection and perhaps that H13 and H16 are already shorebird-adapted in this region.

### Rates of AIV reassortment depend on avian host

Influenza evolution occurs both via nucleotide mutations within each of the eight genomic segments and via reassortment of these segments. So far, we have interrogated how switching from reservoir to non-reservoir hosts impacts nucleotide mutations and the selection on them. To estimate whether reassortment is also impacted by the avian host, we look for switches in HxNx subtype across the branches of the internal segment trees. In this way, we are able to see how the continual accumulation of mutations in, say, PB2 interacts with changes in the HA and NA segments. Admittedly, this is a rough estimate of the true reassortment rate as genomic reassortment can involve any combination of the 8 segments and has been shown to preferentially reassort certain segments together^29,30^, but we feel the patterns of reassortment between HA, NA, and internal segments is a good approximation because the trends are relatively consistent between host groups.

We infer reassortment events at the branch level based on changes in the DTA-inferred HxNx subtype (Figure 5A, see methods). We then divide up the reassortment events by host category and compute a reassortment rate as the total number of reassortant events divided by the total amount of time on branches from that category (Figure 5B). We infer low rates of reassortment in all domestic categories as well as the catch-all non-reservoir wild bird category. This result likely reflects single subtype spillover events into isolated populations, which preclude reassortment. In contrast, reservoir hosts and wild shorebirds (Figure 5B-C) have higher rates of reassortment. These rates are influenced by a variety of factors including host infection rate (as reassortment requires co-infection), host mixing and ecological patterns, and segment genotype compatibilities. Higher rates of reassortment in reservoir birds likely reflect high prevalence of AIV in highly-mixed populations in addition to a decent viral tolerance for different segment combinations. Interestingly, non-reservoir wild shorebirds show particularly high rates of reassortment, though it is unclear whether this is due to the mechanisms just mentioned or a potential selection for shorebird-adapted internal segments as was noted for a clade of H5N1^31^.

**Figure 5:**
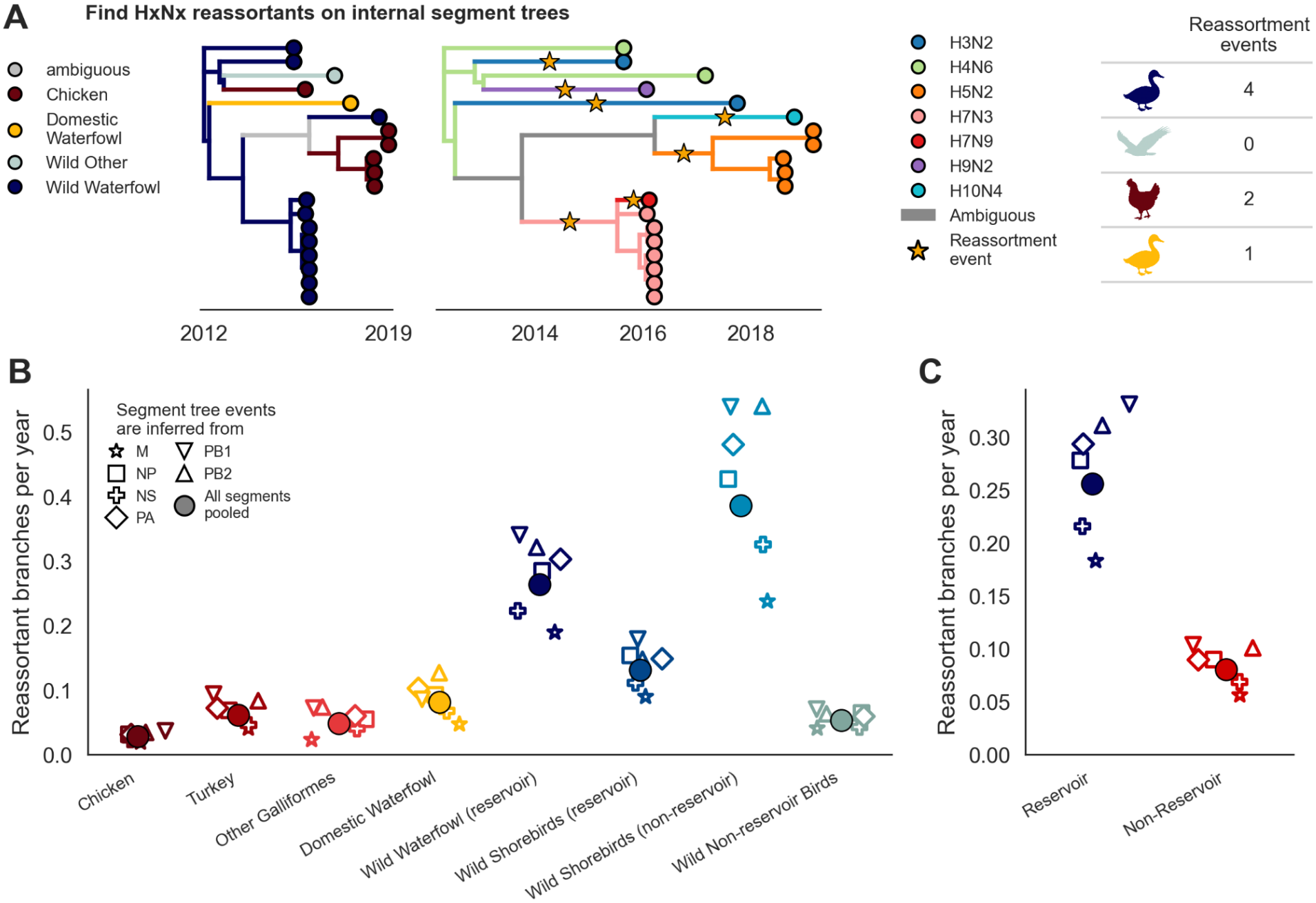
Reassortment rates are high in wild waterfowl and shorebirds and low in avian non-reservoir hosts. A) Schematic of estimating reassortment rates from HxNx transitions on trees of the internal segments (PB1, PB2, PA, NP, M, NS). An example clade from the PB2 tree is colored by host category (left) or colored by each branch’s reconstructed HxNx subtype (right). A reassortment event (gold star) is inferred when a branch’s subtype differs from that of its nearest ancestor that was confidently reconstructed (not ambiguous). The table shows the number of reassortment events per host category in this example clade. B) Reassortment rate (reassortant branches divided by amount of time on branches, in years) across host categories. Reassortment is estimated separately on the tree of each internal segment (unfilled points), and pooled across these six segments (filled circle). C) Reassortment rates estimated from all reservoir versus non-reservoir branches.

## Discussion

Though it is well-known that birds are a reservoir for influenza A virus, avian hosts are often treated as a monolithic group rather than an amalgam of different species and ecologies. In this manuscript we investigate the hypothesis that while AIV can readily infect many avian hosts, evolution of the virus may not be the same across them. Consistent with the idea that AIV is best adapted to the reservoir hosts, we find that influenza sampled from non-reservoir birds have higher dN/dS across all genes, with the largest differences in HA, NA and NS1 (Figure 3C-D). This difference is not driven by an overall increase in replication or error rate (Figures 2A and 3B), but rather by an increase in nonsynonymous change that is either driven by positive selection for protein coding change, or a relaxation of purifying selection in these hosts. In most non-reservoir host categories, we see high rates of nonsynonymous mutation accumulation in HA and NA, but not NS1 (Figure 3F), showing that substitutions in HA and NA propagate to viral descendants as AIV transmits through non-reservoir hosts and suggesting selection for changes to these proteins. The high dN/dS but relatively lower rate of nonsynonymous mutation accumulation in NS1 suggests that NS1 either experiences relaxed purifying selection in non-reservoir hosts, or that there is selection within individual hosts that does not confer an advantage to the next host.

By comparing pairs of host categories, we can infer how ecological differences might impact AIV evolution. For instance, domestic waterfowl were domesticated from species of reservoir birds, but they are raised in isolated, non-migrating groups, and usually without access to water (i.e. lakes or ponds) that their wild counterparts typically gather at. Comparing AIV dN/dS between domestic and wild waterfowl, we see an increase in NA and NS (Figure 3D), suggesting that domestication of reservoir species may apply selective pressure to those genes. Similarly, a comparison of wild shorebird hosts carrying H13 and H16 (for which they are the reservoir) to wild shorebirds infected by other subtypes indicates how the exact same host biology and ecology can impose differing pressure on AIV depending on how well adapted the viral subtype is to that host. We estimate higher dN/dS in non-reservoir versus reservoir shorebirds for a handful of genes, including HA, where we also detect a large number of recurrent substitutions (Figure 4B). Some of the shorebird-specific repeated substitutions in HA occur every time the virus jumps into shorebirds (Supplementary Figure 8), implying very strong selection to alter the HA protein near the receptor-binding pocket (Supplementary Figure 9). This finding fits well with known differences between receptor-binding specificities of AIV isolated from gulls versus ducks^28^.

In chickens, we identify host-specific recurrent mutations in many genes and, interestingly, several of these have been shown to be mammalian-adaptive by increasing polymerase activity in mammalian cells. Domestic chickens are a common source of contact between humans and AIV, so it is important to note that mammalian-adaptive mutations also appear to be selected for in chickens. These transcription- and replication-enhancing mutations could reassort with mammalian-adapted surface proteins to pose a threat of human infection. Additionally, chickens may also display intermediate receptor-binding biology between wild birds and humans. While human-adapted influenza canonically uses ɑ-2,6 sialic acid receptors prevalent in the human respiratory tract and AIV binds ɑ-2,3 sialic acid receptors on duck intestinal cells, chickens express both of these sialic acid linkages in their respiratory and intestinal tracts^32,33^. The elevated dN/dS (Figure 3C-D) and recurrent mutations (Figure 4B) in chicken HA and NA could reflect selection for altered receptor-binding, though we cannot say how these changes impact ɑ-2,6 sialic acid binding. These results offer a point of caution that some human-adaptive viral changes may also be advantageous for the virus when infecting chickens.

This study has several limitations, largely stemming from the fact that avian influenza is a very complicated system comprised of migratory animals that come into contact at unpredictable intervals, exhibit varying degrees of isolation, transmit virus via disparate modes, have differences in cellular receptors and innate immunity, acquire complicated infection histories and develop an uncertain amount of cross-subtype protection. Because of this, we necessarily make generalizations, and have chosen to focus on broader trends in the evolution of IAV as it switches between avian hosts. However, this means we are blind to subtype-specific effects as well as species-specific effects since we largely categorize hosts at the taxonomic order level (Figure 1A). Reservoir waterfowl of the order *Anseriformes* consist of hundreds of bird species, including ducks and geese, which have biological and ecological differences that may impact viral evolution. Additionally, mallards are about 46% of the wild waterfowl hosts in our dataset, though this high proportion is due to active AIV surveillance in mallards, and does not necessarily reflect this species disproportionately hosting AIV. Another feature of our study, which is a limitation in another light, is that we do all analyses at the branch-level rather than within particular clades or spillover events. This is intentional because the transmission history between hosts is so complex that defining clades becomes very dependent on which birds were sampled, and AIV sampling is not consistent between host species. By using all branches in a given category, we believe the specific sampling effects are smoothed out, allowing real evolutionary differences to be seen. However, because of this, we are not able to compare the relative sizes of spillover events in different hosts, nor are we able to estimate the fitness of individual mutations by comparing their spread within clades.

By taking a holistic view of how AIV proteins evolve after switching avian hosts, our work suggests that AIV is not a uniform pool of virus, but rather a dynamic network of different bird hosts imposing different pressures on the virus. Differences in bird species and ecology are enough to drive positive selection throughout the genome, with particularly strong effects on HA, NA and NS1. Because AIV spills from reservoir into non-reservoir birds frequently, it provides a natural experiment, allowing us to pick out potentially host-adaptive mutations as those that repeatedly occur after the host switch. The host-specific mutations that are selected for, and a general increase in protein-coding evolution in non-reservoir birds, are relevant when considering the pandemic risk of AIV reservoir spillover via an intermediate of domesticated birds.

## Acknowledgements

We gratefully acknowledge all authors and laboratories that collected and sequenced the samples of AIV analyzed here. We also thank Cécile Tran Kiem for useful discussions on the method for identifying recurrent, host-enriched mutations. TB was funded as a Howard Hughes Medical Institute Investigator. LM is a Pew Biomedical Scholar and was funded by the National Institutes of Health under grant number R01AI195533.

## Methods

### Data

All influenza A sequences with “aves” host (virus lineage ID: 197911, taxid: 8782) were downloaded from NCBI Virus on March 10, 2026. The metadata along with information in the isolate’s name was used to determine genomic segment, HxNx subtype, host, sampling location, and collection date.

### Host categorization

Based on the actual host information encoded by the metadata or isolate name (which can be a common name or latin name at the species, genus, or order level) we created a TSV mapping each observed host to one of these categories: chicken, turkey, other galliformes (ex: guineafowl, quail, pheasant), unspecified poultry, domestic waterfowl, ratites, pigeons, wild waterfowl, shorebirds, accipitriformes, vultures, owls, passerines, falcons, “wild other” (all other wild birds), or ambiguous. Each of these categories then maps to a taxonomic order, as well as a status as wild or domestic. In many analyses, we pool accipitriformes, vultures, owls, passerines, falcons and “wild other” into a single category called wild non-reservoir birds.

### Phylogenies and discrete trait analysis (DTA)

Sequences were separated by segment, and then filtered to a minimum collection year of 1950, and a minimum length approximately equal to 90% of the total reference sequence length (PB2=2100nt, PB1=2100nt, PA=2000nt, HA=1600nt, NP=1400nt, NA=1300nt, M=900nt, NS=750nt). Then, for each segment and HA (1-16) or NA (1-9) subtype separately, we subsampled the available sequences to get a maximum of 30,000, which we used to construct the tree. This total includes a maximum of 10,000 domestic sequences and 20,000 wild sequences, both of which were sampled as evenly as possible over time. This was meant to enrich for evolution in the host reservoir while still capturing as many spillovers as possible.

We assembled a separate Nextstrain build^34^ for each segment and HA or NA type (31 total workflows and resulting trees). For each, the subsampled sequences and an outgroup sequence were aligned to a reference using MAFFT^35^. The H6N2 isolate A/mallard/Wisconsin/15/1974 is used as a reference sequence for all internal segments and the equine H7N7 influenza sequence A/equine/Detroit/3/1964 is used as an outgroup^36^. Each HA and NA subtype use a subtype-specific reference, and an outgroup sequence from the most closely related sister HA or NA subtype.

Maximum-likelihood trees were then inferred using IQ-TREE^37^ and TreeTime^38^ was used to estimate a clock rate and internal node times, using the outgroup sequence to root the tree on. Ancestral nucleotide sequences were reconstructed at each internal node using TreeTime, and then translated to amino acid sequences using augur translate^39^. Discrete trait analysis was performed on subtype, host category, host order, domestic-vs-wild status on each internal node. Throughout this paper, DTA assignments are only used if the posterior confidence is 90% or higher, otherwise nodes are considered ambiguous for the trait.

All trees are in auspice JSON format and can be interactively visualized at nextstrain.org/groups/blab?filter=avian-influenza with PB2 for example at https://nextstrain.org/groups/blab/avian-influenza/pb2.

### Reservoir categorization

The influenza reservoir is defined as wild shorebirds (*Charadriiformes*) for H13 and H16 subtypes and wild waterfowl (*Anseriformes*) for influenza viruses of all other subtypes. This is trivial to define for HA trees and at the tips of all trees where HxNx subtype is included in the metadata. For the internal branches of all non-HA segment trees, we employ DTA-inferred subtype to determine reservoir status.

### Coordinate mapping for HA and NA subtypes

We align each HA and NA subtype to a reference sequence of the same subtype, so that our analyses of these diverse and rapidly-evolving proteins can be as accurate and complete as possible. Due to indels, the subtypes differ in length by 1-10 amino acids. However, to compare positions from one HA or NA subtype to another, we must align the different subtypes to a common coordinate system. We aligned the coding sequence of all HA reference sequences to H3 and all NAs to N2 using a pairwise alignment with the BLOSUM62 substitution matrix. Then, for each subtype, we build a mapper from every position in the native coordinate space into the shared coordinate space, with insertions relative to H3 or N2 being ignored for analyses in shared coordinate space.

### Bootstrapping for confidence intervals

Many analyses use bootstrapping to obtain confidence intervals. The bootstrapping works as follows: for a given set of branches (defined by host category, subtype, etc), we resampled the same total number of branches with replacement (meaning a given branch can be included multiple), and then calculate the metric on this new subset of branches. We repeat this 2000 times. This strategy allows us to see how much a metric is driven by values on outlier branches (which will be randomly excluded or included many times via bootstrapping).

### Fourfold degenerate site mutation rate computation and spectra

For each nucleotide mutation observed across each tree, we determine the sequence of parent node at the codon where the mutation occurred. We then determine if it occurred at a fourfold degenerate site (i.e. a position where any nucleotide mutation leads to a synonymous change).

We require that the site be fourfold degenerate across all genes/reading frames it overlaps. We count the number of fourfold degenerate mutations that happen on branches of a particular host category, ignoring branches with ambiguous traits, as well as the specific nucleotide change that happened (e.g. A->T). A rate is then calculated by dividing this count by the cumulative amount of time (in years) on branches of that host category and by the number of available four-fold degenerate sites. Rates are calculated separately for each segment and then averaged to give a genome-wide fourfold degenerate site rate.

Mutation spectra are calculated as a proportion of all fourfold degenerate mutations observed that fall into each of the 12 specific mutation types. The transition to transversion ratio is then calculated as the total count of transitions (A->G, G->A, C->T, T->C) over transversions (all others).

We applied the same methodology to trees of human influenza A/H3N2 and A/H1N1pdm.

To compare the transition to transversion ratio between pathotypes, we classified each H5 and H7 sequence as HPAI or LPAI, and considered all other HA subtypes to be LPAI. A H5 or H7 sequence was considered HPAI if at least 3 of the 4 residues preceding the cleavage-site arginine were basic (R or K). To categorize mutations on internal branches of the tree, we designated a branch as HPAI if every descending tip was HPAI (and same with LPAI). Branches with a mix of HPAI and LPAI descendants were excluded from this analysis.

### dN/dS calculations

A counting method was used to compute dN/dS ^40^ across all branches of a given host category. Each nucleotide mutation across the tree is classified as synonymous or nonsynonymous then added to a gene-wide/host-specific tally. For each gene, we find the number of possible synonymous and nonsynonymous sites from the ancestral sequence of the tree. To do this, we apply all 9 possible nucleotide mutations to each codon of the ancestral sequence, counting the number that result in a synonymous or nonsynonymous mutation, and dividing by 3 so that each codon contributes 3 total sites to the gene-wide count. Mutation rates in Figure 3B were computed by normalizing observed mutations by these site counts for the 8 major genes (HA, NA, PB2, PB1, PA, NP, M1, NS1).

The dN/dS ratio is then computed as observed over possible nonsynonymous mutations divided by observed over possible synonymous mutations. We compute dN/dS for the major protein on each of the eight segments. For HA and NA, we both compute subtypes separately on each tree, and using a pool of branches from all subtype trees. We get 95% confidence intervals from bootstrapping branches (see above). We used the same method to compute dN/dS across human H3N2 genes.

To test whether the difference in dN/dS between two host categories was significantly different, we performed a permutation test where: 1) all branches from both groups were pooled, 2) the pool was randomly divided into two groups equal to the number of branches from the two host categories, 3) the difference in dN/dS between the two randomized groups was computed, 4) the first 3 steps were repeated for 2000 permutations to create a null distribution, 5) a p-value was determined by checking what proportion of the null distribution values were greater than or equal to the observed dN/dS difference, 6) p-values were Bonferroni-corrected within the 8 genes. We marked specific gene and host dN/dS differences as significant if the dN/dS difference was at least 0.02 and the corrected p-value was less than 0.01.

### Nonsynonymous mutation accumulation rate calculation

For all branches assigned to non-reservoir host categories, we walk backwards (towards the root) until a reservoir branch is encountered. We sum the amount of time and the nonsynonymous mutations across all branches on this path. Using this nonsynonymous accumulation count and length of time for all branches in a host category, we computed a rate of nonsynonymous mutation accumulation after the virus left the reservoir using linear regression. If no reservoir branches are inferred in the ancestry of a non-reservoir branch, it is excluded from this analysis. Bootstrapping was used to give the 95% confidence intervals (see above).

For comparison, nonsynonymous mutation accumulation rates were computed for both reservoir host categories from the amount of mutations accumulated along a series of reservoir branches (not necessitating a host switch as this category is typically ancestral and traces back to the root).

### Recurrent, host-specific mutation identification

To identify mutations that are likely adaptive to specific avian host, we looked for mutations that 1) occur repeatedly when the virus switches from reservoir into this host and 2) that are also observed in this host much more commonly than in the reservoir. For the first requirement, we set a threshold number of independent times we must observe this mutation happening. Because the HA and NA trees have many fewer samples than the internal segments, we set the threshold depending on the total number of sequences from the host category on a given tree. For fewer than 100 samples, the threshold is 3; for 100-1000 samples, the threshold is 5; for more than 1000 samples, the threshold is 10.

If a mutation passes this threshold, we check the second requirement: host-specific occurrence. To do this, we construct a 2x2 contingency table from the number of times we observe this mutation occurring in the host category versus the reservoir, and the total number of amino acid substitutions observed on branches where this mutation was possible in this host category versus the reservoir. For the mutation to be possible, we just require that it is not already present on the parent branch (ex: 211V can only occur on branches where the parent had amino acid other than V at 211). From the contingency table we compute an odds ratio and run a one-sided Fisher’s exact test. The p-value from the Fisher test was corrected for multiple testing using Bonferroni correction to give a q-value. Bonferroni corrections were done across all mutations within each HA subtype, NA subtype, or internal segment.

We call a substitution a hit by this method if it reached the occurrence threshold (showing repeated occurrence), has an odds greater than or equal to 3 (showing host-specific enrichment), and q<0.05 (showing significance of the enrichment).

### Reassortment rate estimation

Rates of reassortment are estimated from changes in the HxNx subtype across the branches of trees of the internal segments. To do this, we count every branch of each host category where the HxNx differs from the HxNx-subtype ancestral to it. If a branch’s direct parent has an ambiguous subtype (i.e. was assigned a subtype by DTA with confidence lower than 90%), we trace back to the grandparent branch, and repeat this process until we find an unambiguously-called subtype in order to determine reassortment, or lack thereof. Counts are then normalized by the total amount of time on branches of the host category with a confidently-assigned subtype. Reassortant branch counts and time on branches are reported separately for each of the 6 internal segment trees, and as a pooled average. Again, 95% confidence intervals come from bootstrapping (see above).

## Code availability

The code to run every tree, analysis and figure in this manuscript is available at https://github.com/blab/avian-host-evolution. Custom code to perform analyses and produce figures was written in collaboration with Claude Code.

## Supplementary Figures

**Supplementary Figure 1:**
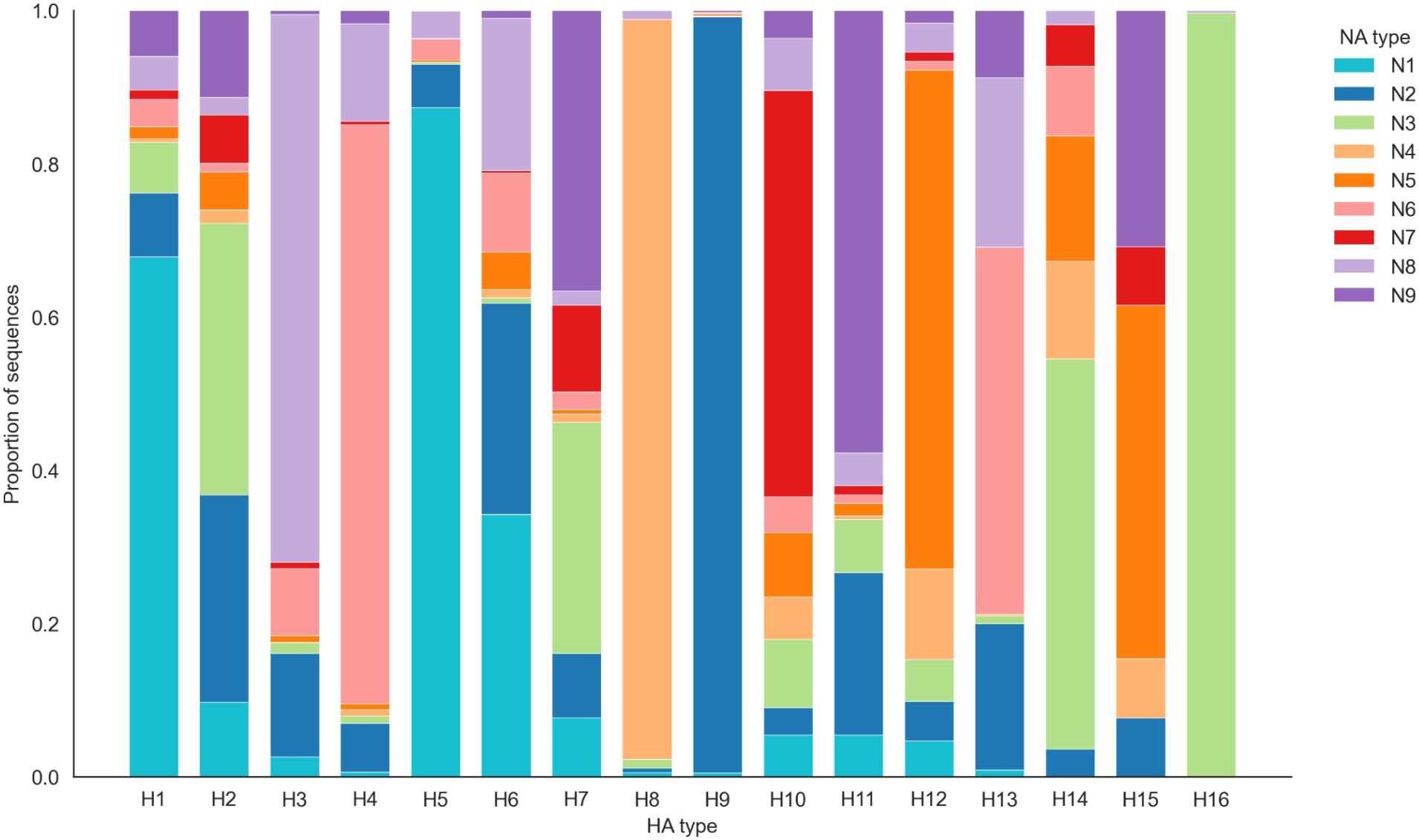
HxNx combinations observed in the dataset. For each HA type, the proportion of sequences with each NA type is plotted.

**Supplementary Figure 2:**
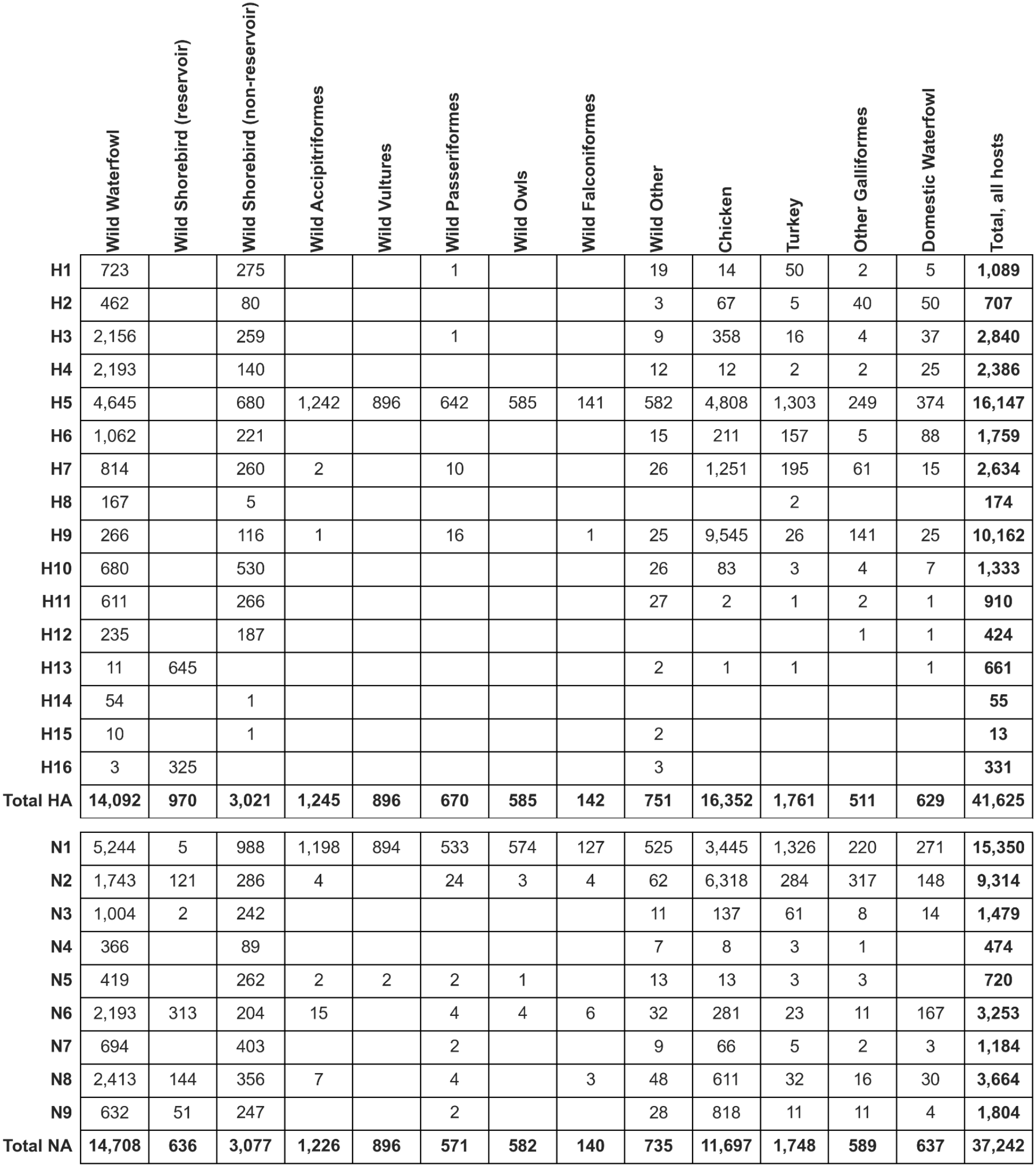
Number of sequences per host group per HA and NA subtype. For each host category, the number of sequences in our dataset of each HA and NA subtype is listed.

**Supplementary Figure 3:**
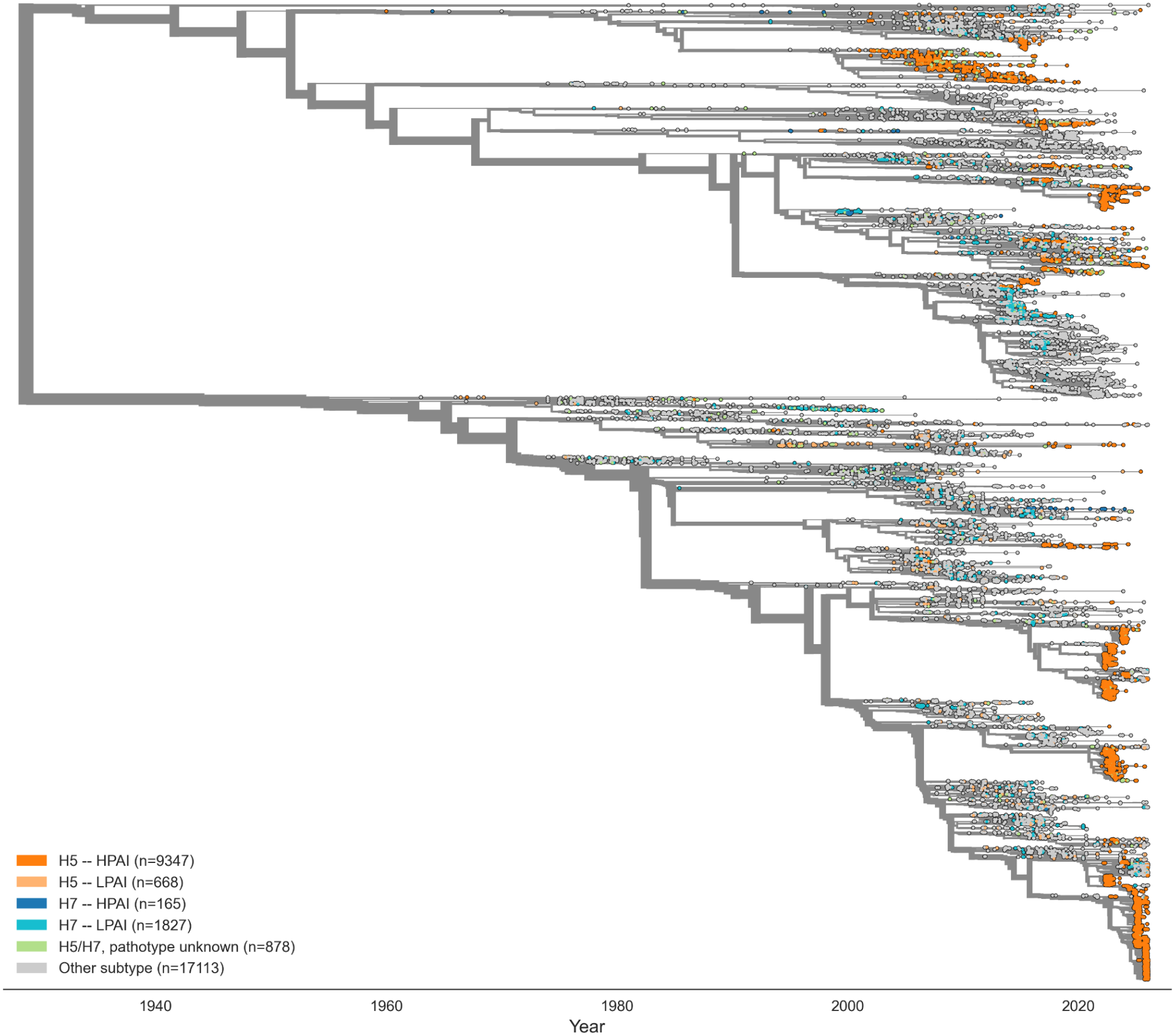
Distribution of highly pathogenic avian influenza (HPAI) and low pathogenic avian influenza (LPAI) across the PB2 tree. The pathotype (HPAI or LPAI) of every H5 or H7 sequence is determined by the sequence at its HA1/HA2 cleavage site. The PB2 is shown here highlighting all H5 and H7 sequences by their pathotype, and the total number of tips per category is listed in the legend. Sequences of PB2 from H5 or H7 viruses where the HA sequence is not included in this study are marked as unknown pathotype.

**Supplementary Figure 4:**
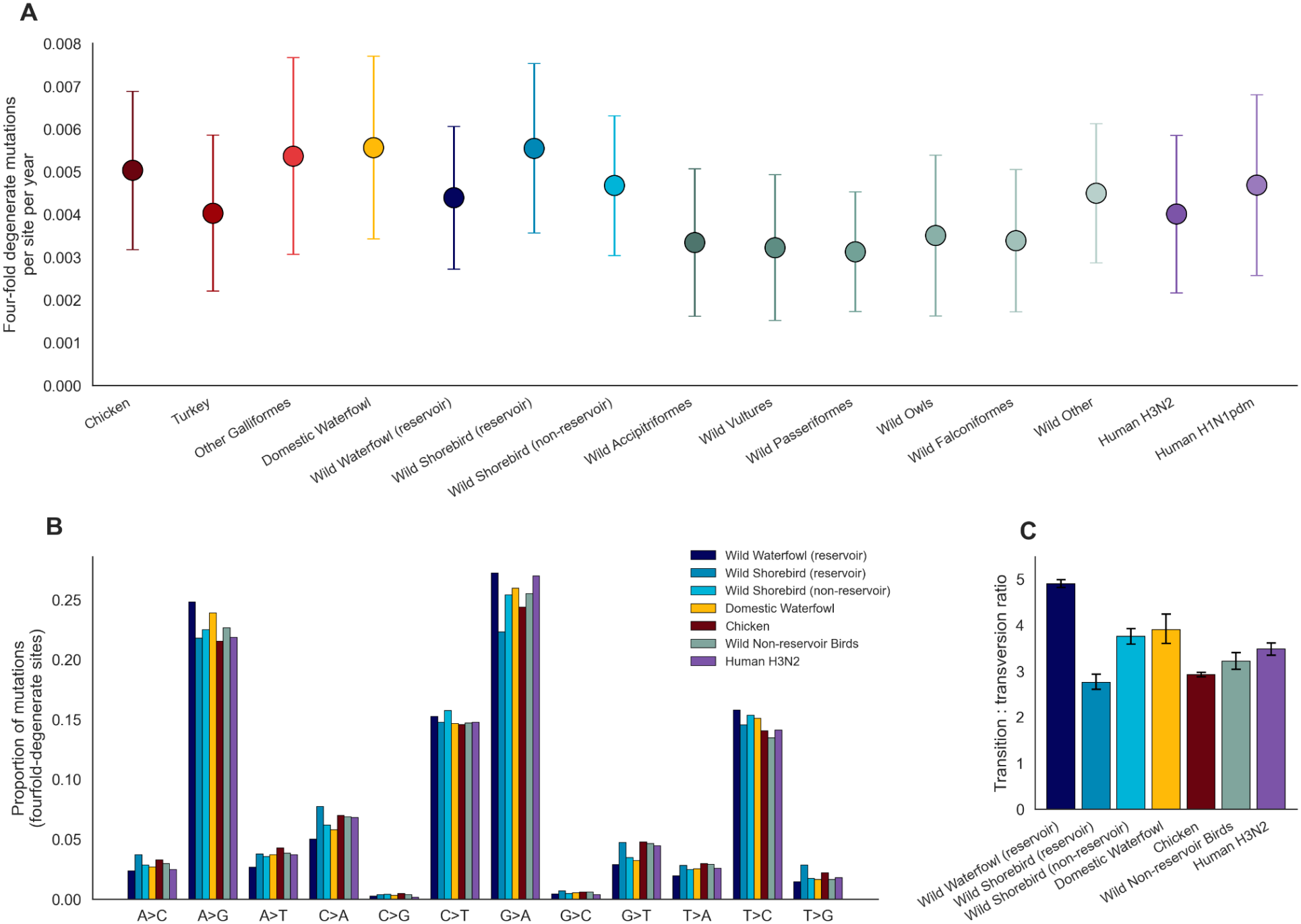
Mutation rate and spectra, computed from internal segments only. Figure 2, but computed using only the internal segments (PB2, PB1, PA, NP, M, NS). A) Mean mutation rate (per site per year) at four-fold-degenerate sites across the 6 internal segments calculated for each avian host category and the two human seasonal influenza A subtypes. Error bars show ±1 standard deviation across the 6 segments. B) Proportion of mutations falling into each of the 12 mutation types at fourfold-degenerate sites in the internal segments. C) Transition to transversion mutation ratio at fourfold-degenerate sites in the internal segments. Error bars show 95% confidence intervals from 2000 bootstrap resamples of internal branches.

**Supplementary Figure 5:**
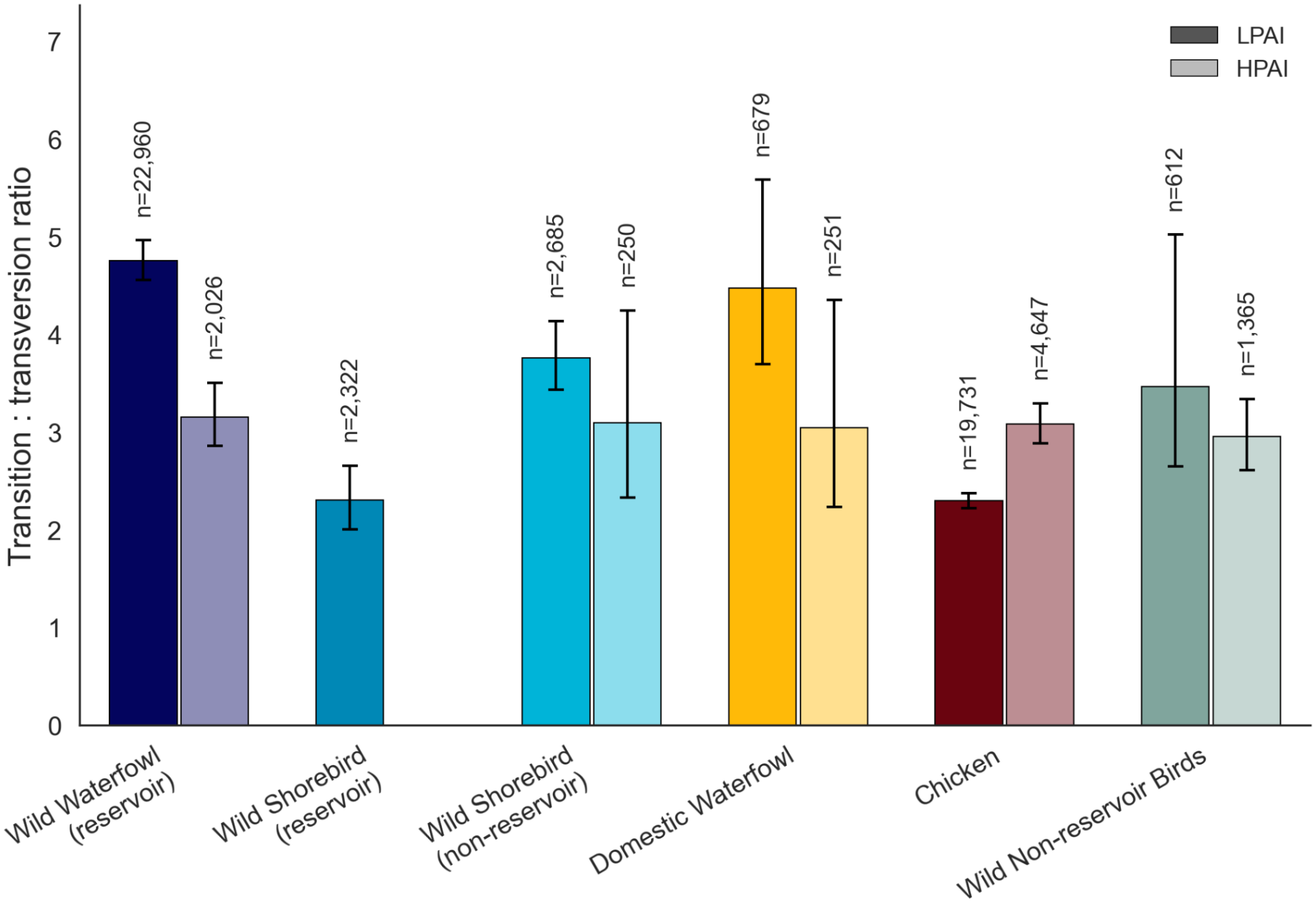
Transition to transversion ratio depends on pathotype. Transition to transversion mutation ratios at four-fold degenerate sites in HA for the indicated host categories, separated by highly-pathogenic avian influenza (HPAI, light shading) versus low pathogenic avian influenza (LPAI, dark shading). Pathotype of H5 and H7 sequences is determined by the presence of a multibasic (HPAI) or monobasic (LPAI) cleavage site. All subtypes other than H5 and H7 are considered LPAI. Branches of each HA-specific tree are classified as HPAI if every sampled tip descending from that branch is HPAI, and likewise for LPAI. Error bars are 95% confidence intervals from bootstrap resampling of branches. Text above each bar gives the number of mutations at four-fold degenerate sites in the indicated category.

**Supplementary Figure 6:**
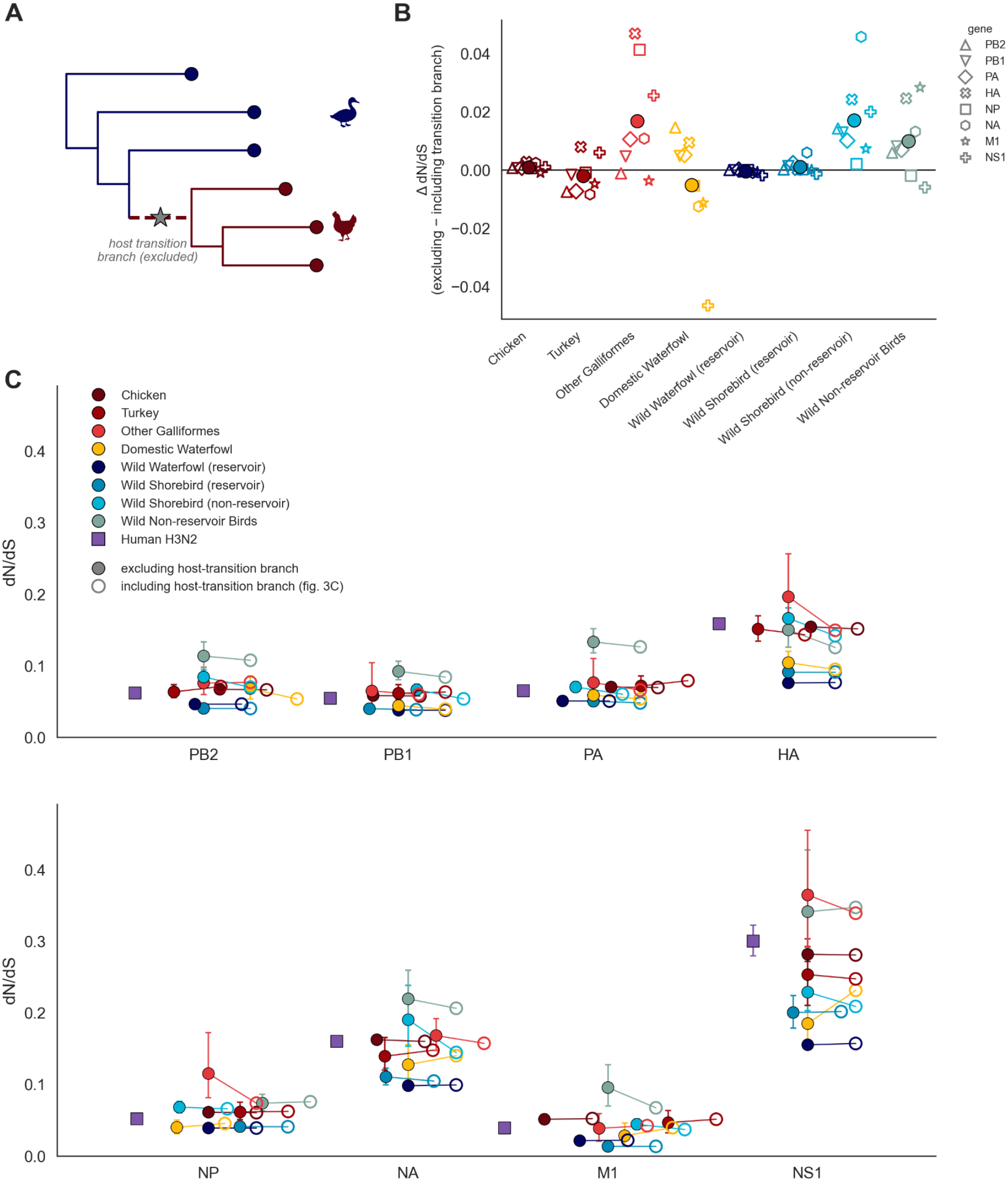
Differences in dN/dS are not solely driven by host transition branches. A) Example phylogeny showing the virus switching from wild reservoir host to chickens, with the transition branch marked by a star. B) Difference in dN/dS when the host transition branch is excluded, by gene and host category. C) For each gene and each host category, dN/dS is calculated as in Figure 3 (hollow markers) and via the same method, but excluding the branch where the virus transitions host categories (solid markers).

**Supplementary Figure 7:**
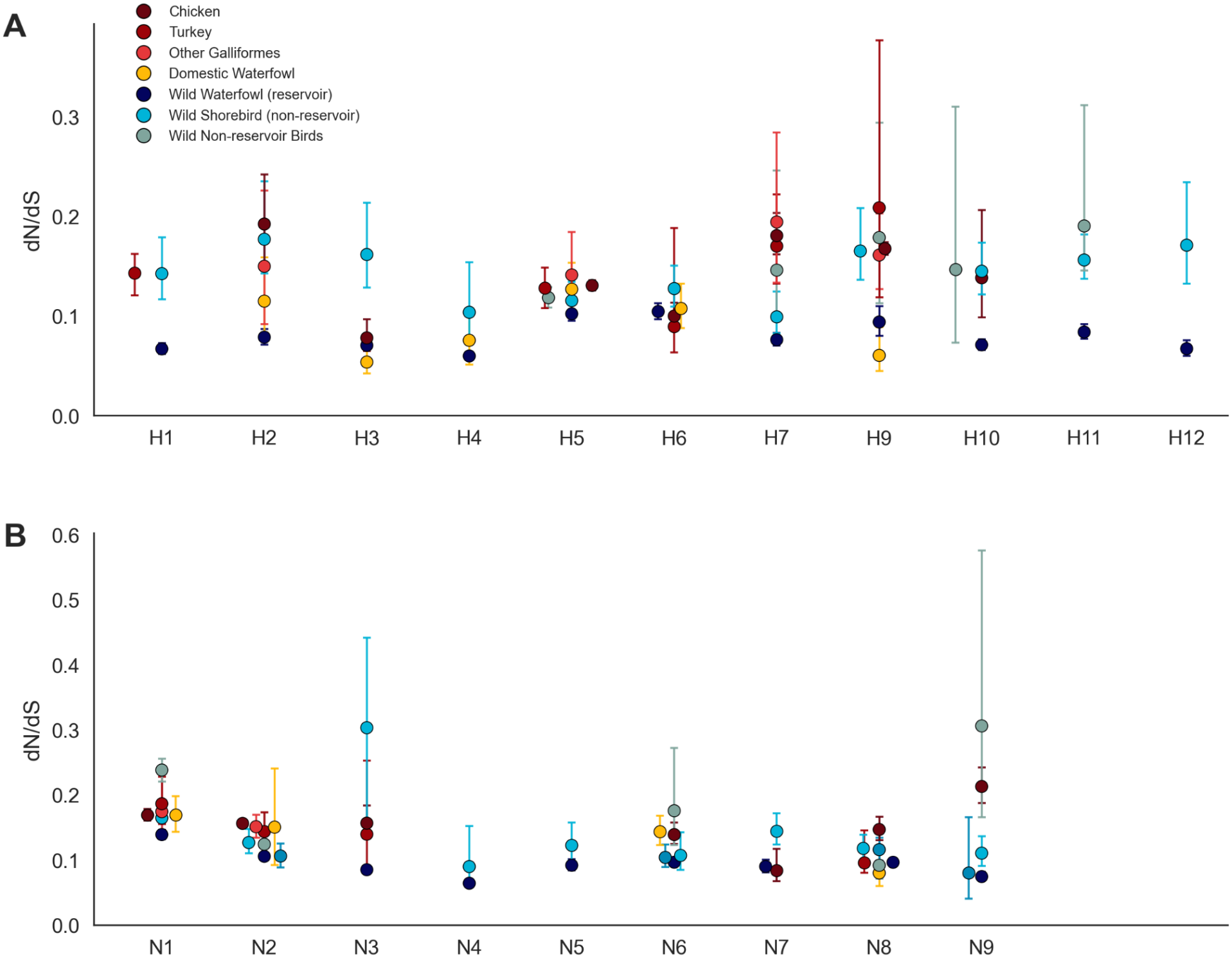
Host-specific dN/dS ratios, by HA- and NA-subtype. A) dN/dS per HA subtype. Only host categories with ≥25 sequences are plotted and only HA subtypes with at least two categories are plotted. Error bars show 95% confidence intervals from bootstrap branch resampling. B) dN/dS per NA subtypes, by host category as in (A).

**Supplementary Figure 8:**
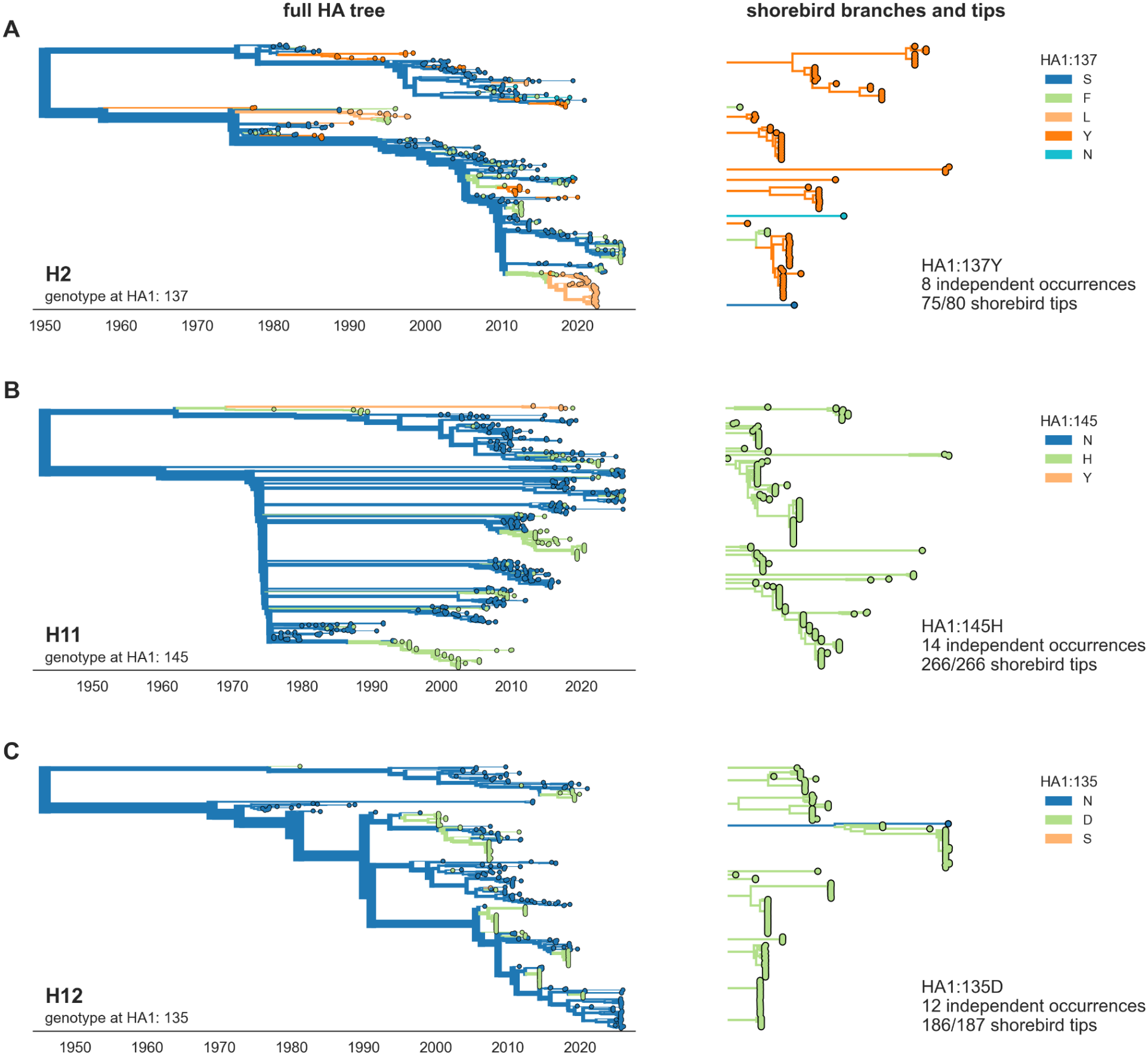
Examples of strongly-enriched shorebird HA1 mutations. A) The full H2 tree, including all host categories is colored by the genotype at HA1 residue 137 (in the native coordinate system). On the right, an exploded tree view of all shorebird branches and tips is plotted, to illustrate the number of times the shorebird-enriched mutation occurred as well as the number of shorebird samples that have that mutation. B) Same as (A) but for H11 mutation HA1 145H. C) Same as (A) but for H12 mutation HA1 135D.

**Supplementary Figure 9:**
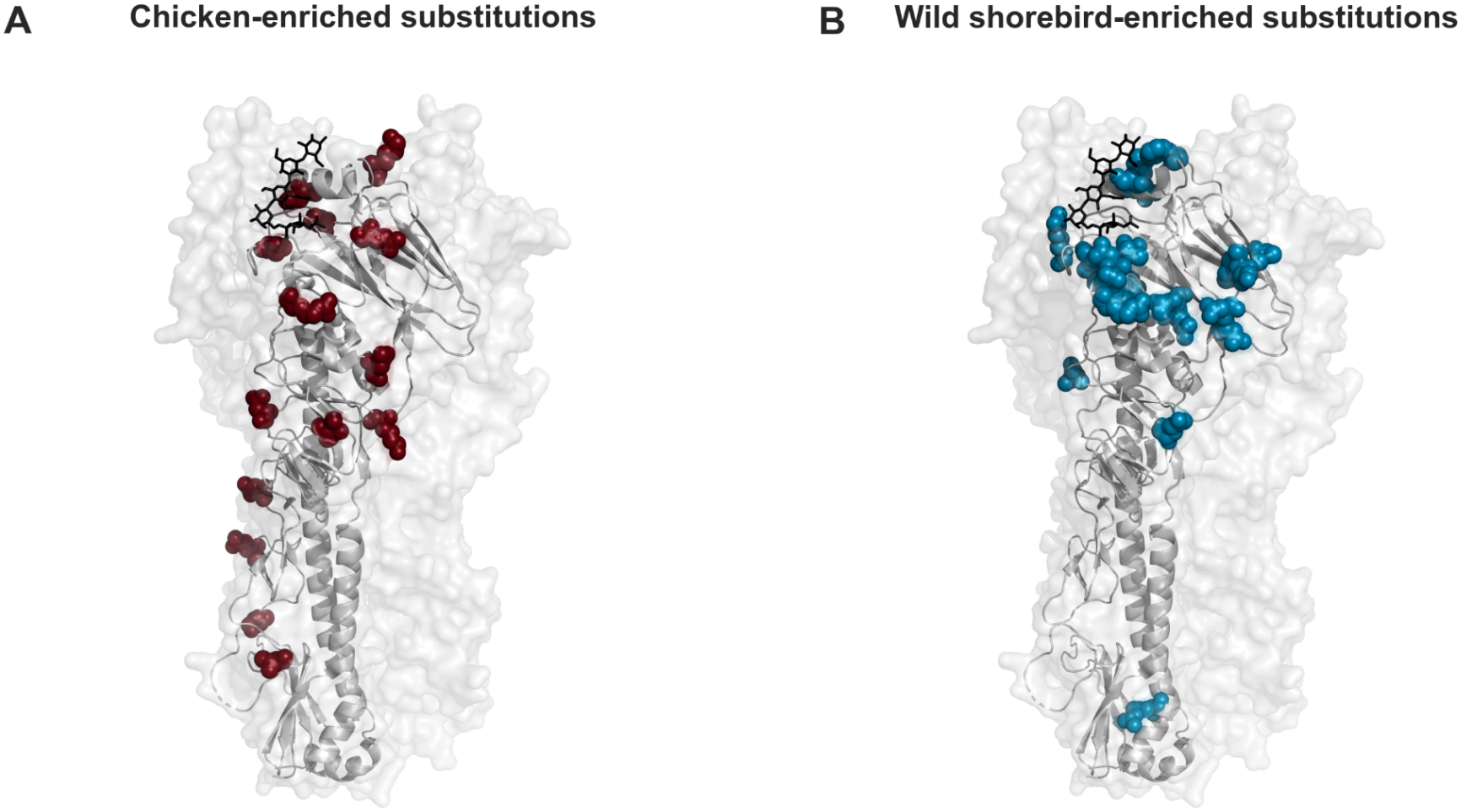
Structural locations of chicken- and shorebird-enriched substitutions on the hemagglutinin protein. A) The identified chicken-enriched HA substitutions are highlighted in red on the structure of an H3 hemagglutinin protein with the sialic acid moiety shown by black stick representation (PDB 2yp4). B) same as (A) but with non-reservoir shorebird hit mutations highlighted in blue.

## Notes

### Competing Interest Statement

The authors have declared no competing interest.

